# Different Drug Targets, Shared Responses: A Systems Pharmacology Analysis of Anti-Inflammatory Mechanisms

**DOI:** 10.64898/2026.12.21.775726

**Authors:** Jose Manuel Mas, Esther Ramirez, Xavier Daura

## Abstract

Inflammation is controlled by interconnected receptors, enzymes, transcription factors and soluble mediators. This makes it difficult to explain why drugs with different primary targets can produce partly similar outcomes, or why a treatment may be favorable in one molecular context but not in another. We used a signed Human Protein Network and an ensemble of 100 independently trained xModels to compare nine anti-inflammatory treatment templates representing all distinct drug-target combinations identified among 47 inflammation-indicated treatments in our database, anchored to diflorasone, fluticasone propionate, flurbiprofen, hydrocortisone, mefenamic acid, ibuprofen, dexamethasone, antrafenine and bendazac.The xModels completed 229,448 unknown edge signs in a fixed 14,743-node topology while learning 96 therapeutic-direction restrictions. Models reached a median loss of 0.1395, a median geometric compliance score of 86.98%, complete signal coverage and a median evaluable-restriction compliance of 97.92%. Pairwise sign disagreement was close to 50%, showing that many different network completions satisfied the same biological constraints. Treatment perturbations were then propagated for three spatial cycles and analysed at effector, mediator, target-sensitivity and virtual-patient levels. Despite distinct entry points, all nine templates produced favorable directions for interleukin-1 beta, MyD88 and NF-κB p65. Complement C3 and CCR2 were favorable in eight templates, while TLR3, TLR9, CXCR2, C3aR1, myeloperoxidase, VE-cadherin and the substance-P receptor were favorable in seven. Glucocorticoid-like and cyclooxygenase-like templates formed recognizable mechanistic families, whereas bendazac remained an outlier. Ibuprofen connected both families through a mixed COX/PPARγ target architecture. Patient-level oriented scores were heterogeneous: only the diflorasone and dexamethasone templates had positive means across all 100 virtual patients, although every template contained a stable favorable subset. These percentages are stability-filtered mechanistic subsets, not predicted clinical response rates. Overall, the results support a conserved IL-1β–MyD88– NF-κB inflammatory core, surrounded by target-dependent downstream branches. The study also provides a compact, reproducible description of xModels training that can support future systems-pharmacology and in silico trial work.

**SCOPE:** This study asks a simple question: when anti-inflammatory treatments enter the molecular system through different targets, which downstream responses are shared and which remain treatment-specific? We address this question with an ensemble of trained specific math-models called xModels and a population mechanism-of-action analysis. The work is intended for mechanistic interpretation and hypothesis generation, not for comparative claims of clinical efficacy.

## 1 Introduction

Inflammation is necessary for host defence and tissue repair, but persistent or poorly resolved inflammation contributes to cardiovascular, metabolic, neurodegenerative, autoimmune and neoplastic disease [1]. Its clinical impact is therefore broad, and the burden of individual inflammatory conditions continues to grow with population ageing and changing exposures [2]. The molecular process is also multicausal. Pathogen- and damage-sensing receptors, cytokines, complement, chemokines, lipid mediators, vascular responses and tissue-specific feedback loops interact rather than act as isolated pathways. A treatment can enter this system at one target and still influence distant biological functions.

Current anti-inflammatory pharmacology reflects this diversity. Non-steroidal anti-inflammatory drugs (NSAIDs) reduce prostaglandin synthesis through cyclooxygenase inhibition [3], while glucocorticoids influence transcription through the glucocorticoid receptor and related nuclear-receptor interactions [4]. These drug classes are clinically useful, but their benefits, adverse effects and patient-to-patient variability cannot be explained by one target alone. Understanding the molecular route between drug binding and downstream response can help to interpret established treatments, identify biomarkers, design combinations and prioritize safer candidates.

Quantitative systems pharmacology and network-based approaches offer a practical way to connect target engagement with downstream biology [5,6]. They can integrate prior knowledge, molecular profiles and pharmacological perturbations into mechanistic models that are inspected at pathway, protein or patient level [7,8]. These approaches complement, rather than replace, experiments and clinical trials: their main value is to make assumptions explicit and to narrow the set of mechanisms that deserve direct testing.

Regulators increasingly recognize the value of modelling and simulation. The US Food and Drug Administration’s final ICH M15 guidance describes general principles for model-informed drug development, including planning, evaluation and reporting [9]. The European Medicines Agency has also advanced guidance for mechanistic models, including physiologically based and quantitative systems-pharmacology approaches [10]. This regulatory direction supports careful use of computational evidence, but it also raises the bar for transparent methods and restrained interpretation.

Here, we compare nine anti-inflammatory treatment templates in a common molecular system. The central hypothesis is that different pharmacological entry points will converge on a conserved inflammatory response core while retaining target-dependent branches. A second aim is methodological: to describe xModels training clearly enough that the ensemble can be cited and reused as a defined computational resource. We therefore report both the internal quality of the trained ensemble and the Mechanism of Action analyses performed using the PMOAS framework built upon it. Figure 1 summarizes the workflow.

**Figure 1.**
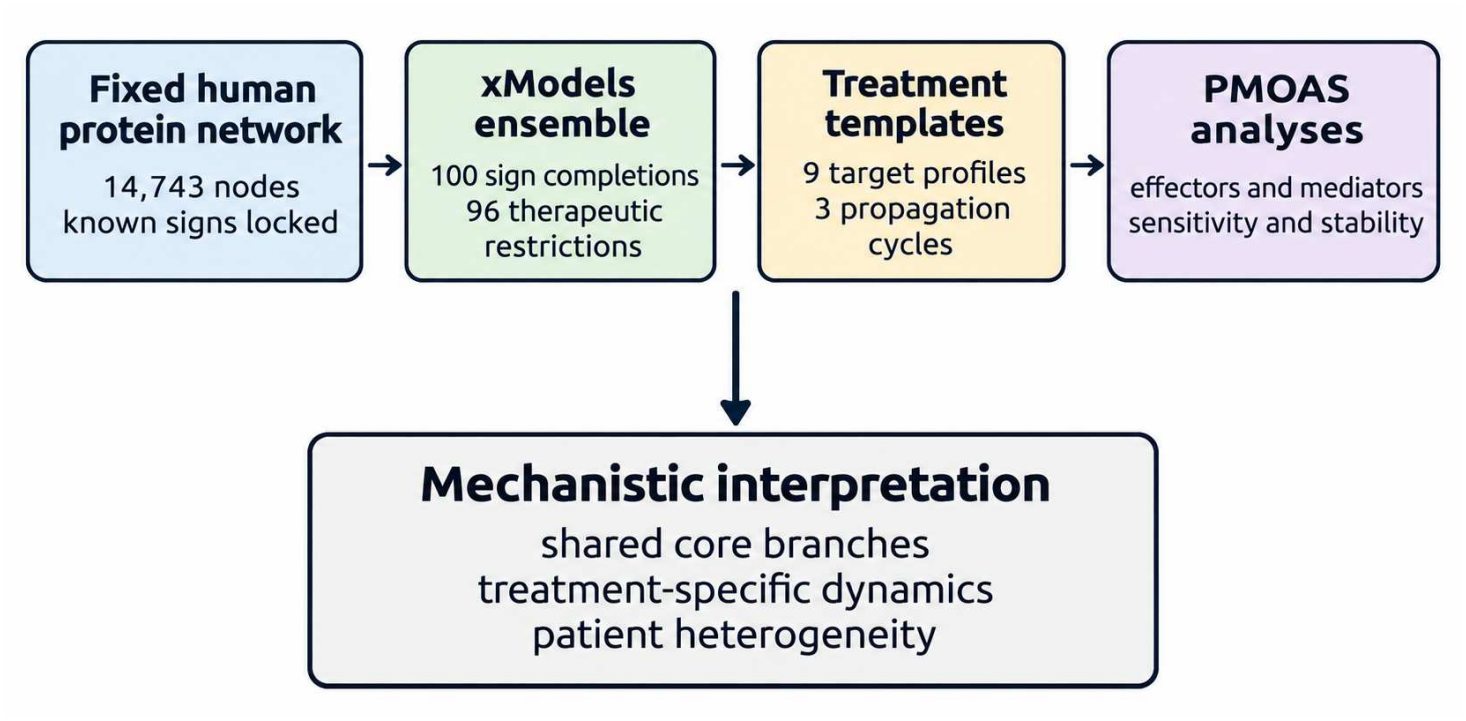
Study design. A fixed signed protein network was completed by 100 independently trained xModels. Nine treatment-target templates were propagated through the ensemble and analysed with PMOAS to identify shared effectors, treatment-specific branches, target dependence and patient-level stability.

## 2 Methods

### 2.1 Study design and treatment templates

Initial curation identified 47 anti-inflammatory treatments. Comparison of their signed drug-target profiles showed that many compounds shared the same encoded target architecture. We therefore collapsed the catalogue into nine non-redundant templates, each named after a representative compound used in the project. Compounds assigned to the same template had identical encoded targets and target directions. At this level, the nine templates cover all 47 treatments in the initial catalogue (Table 1).

**Table 1.** Mapping of 47 anti-inflammatory treatments to nine non-redundant signed target templates.

| **Representative template** | **Encoded signed targets** | **n** | **Treatments represented** |
|---|---|---|---|
| Diflorasone | GR (+) | 28 | Diflorasone, Alclometasone, Amcinonide, Fluorometholone, Betamethasone, Desoximetasone, Fluocinolone acetonide, Ulobetasol, Triamcinolone, Prednisone, Rimexolone, Fluocinonide, Desonide, Cortisone acetate, Paramethasone, Difluprednate, Halcinonide, Tixocortol, Hydrocortisone aceponate, Hydrocortisone acetate, Hydrocortisone butyrate, Hydrocortisone cypionate, Hydrocortisone phosphate, Hydrocortisone probutate, Hydrocortisone valerate, Loteprednol etabonate, Betamethasone phosphate, Prednisolone acetate |
| Fluticasone propionate | GR (+), PR (+), MR (+) | 1 | Fluticasone propionate |
| Flurbiprofen | COX-1 (−), COX-2 (−), SLC36A1 (−) | 1 | Flurbiprofen |
| Hydrocortisone | GR (+), MR (+) | 1 | Hydrocortisone |
| Mefenamic acid | COX-1 (−), COX-2 (−) | 12 | Mefenamic acid, Acetylsalicylic acid (aspirin), Magnesium salicylate, Choline magnesium trisalicylate, Lornoxicam, Nepafenac, Loxoprofen, Dexibuprofen, Droxicam, Morniflumate, Talniflumate, Acemetacin |
| Ibuprofen | COX-1 (−), COX-2 (−), PPARγ (+), SLC36A1 (−), SLC5A8 (−) | 1 | Ibuprofen |
| Dexamethasone | PXR (+), GR (+), MR (+) | 1 | Dexamethasone |
| Antrafenine | COX-1 (−), COX-2 (−), HPGDS (−), KCNT1 (−) | 1 | Antrafenine |
| Bendazac | XOR (−) | 1 | Bendazac |

*Profiles were grouped by exact equality of the encoded target identifiers and signs in the source template. The count n refers to the number of compounds represented by each template. Plus and minus signs denote activating and inhibitory target directions, respectively. Assignment to the same template indicates an identical encoded target input and does not imply compound-level pharmacological or clinical equivalence.*

This grouping was intentionally based solely on target identity and direction. All encoded targets entered the simulations with equal template weights. We did not apply PBPK, exposure, dose-response, tissue-distribution, metabolic, affinity or target-occupancy models. Compounds assigned to the same template are therefore represented identically only at the level of the signed target input used by the model. This computational grouping does not imply pharmacological, pharmacokinetic, therapeutic or clinical equivalence or interchangeability. Compound-specific potency, affinity, exposure, selectivity, efficacy and safety were not modelled and cannot be inferred from these analyses.

The nine representative templates were analyzed in Table 2. A template is the signed target profile supplied to the simulation, not a unique chemical entity. Representative drug names are retained for readability, but results are interpreted at template level.

**Table 2.** Treatment templates included in the comparison.

| **ID** | **Representative label** | **Encoded targets** | **Template note** |
|---|---|---|---|
| M1 | Diflorasone | GR | Shared GR-only profile; 28 glucocorticoids represented |
| M7 | Fluticasone propionate | GR, PR, MR | Multi-receptor corticosteroid profile |
| M12 | Flurbiprofen | COX-1, SLC36A1, COX-2 | NSAID-like profile |
| M13 | Hydrocortisone | GR, MR | Corticosteroid profile |
| M14 | Mefenamic acid | COX-1, COX-2 | Shared COX profile; 12 NSAIDs represented |
| M18 | Ibuprofen | PPARγ, SLC5A8, COX-1, SLC36A1, COX-2 | Mixed nuclear-receptor/COX profile |
| M19 | Dexamethasone | PXR, MR, GR | Multi-receptor corticosteroid profile |
| M25 | Antrafenine | COX-1, HPGDS, KCNT1, COX-2 | Multi-target NSAID-like profile |
| M36 | Bendazac | XOR | Single-target profile |

*GR, glucocorticoid receptor; PR, progesterone receptor; MR, mineralocorticoid receptor; PXR, pregnane X receptor; HPGDS, hematopoietic prostaglandin D synthase; XOR, xanthine oxidoreductase. Target membership reflects the project input and does not imply equal affinity, exposure or clinical potency.*

**Table 3.** Main xModels training settings.

| **Component** | **Setting** | **Interpretation** |
|---|---|---|
| Topology | 14,743 proteins | Fixed across all models |
| Unknown signs | 229,448 edges | Binary sign variables learned by local search |
| Biological constraints | 96 indication restrictions | Therapeutic-direction objectives, inset: drug targets, outset: pathology protein effectors |
| Propagation | 3 tanh updates | Fixed network depth; not time or dose |
| Independent starts | 100 | Complementary network completions |
| Optimizer | Adaptive Metropolis local search | Optimization, not posterior sampling |
| Target Pgeo | 0.90 | Internal aggregate compliance goal |
| Maximum work | 1,000,000 steps/model | Hard computational limit |
| Active restriction floor | 90% | Trimming cannot remove more than 10% |

**Table 4.** Internal quality and structural diversity of the trained xModels ensemble.

| **Metric** | **Ensemble result** | **Meaning** |
|---|---|---|
| Final loss | 0.1395 (0.1302–0.1564) | All-restriction negative log score |
| Pgeo | 86.98% (85.52–87.79) | Geometric mean of probability-like compliance scores |
| Signal coverage | 100% | Restrictions receiving a propagated signal |
| Evaluable compliance | 97.92% median | Directional agreement among evaluable restrictions |
| Training work | 52.5 cycles; 52,500 steps median | Optimization effort |
| Pairwise Hamming distance | 49.90% (49.83–49.98) | Sign disagreement among model pairs |
| Low-consensus edges | 93.132% in 50–<60% bin | Most unknown signs remained ensemble-variable |
| Very-high-consensus edges | 21 in 95–100% bin | Small stable sign subset |

*Values are median (interquartile range) when available. These are internal training metrics, not prospective prediction accuracy.*

### 2.2 Human Protein Network and xModels representation

xModels are signed completions of a fixed Human Protein Network topology. Nodes represent proteins and directed edges represent functional influence. Edge existence and direction were fixed before training. Signs supported by prior knowledge were locked. The unknown variables were 229,448 edge signs in a 14,743-node network. This formulation follows the general logic of signed causal and logical network models [11–14], but the training objective and optimization procedure are specific to xModels.

For a sign assignment s, the weighted adjacency matrix was defined as W(s). Known edges used their fixed sign and unknown edges used their current candidate sign. Each indication restriction r contained a set of molecular inputs and a set of valid effector votes. From 1,540 source drug-target profiles, 1,194 unique signed profiles were retained after removing 346 duplicates (1,540 − 346 = 1,194). Separately, 54 targets with tied sign votes were excluded from the signed target definitions used to construct the restrictions. This target-level exclusion was independent of profile deduplication and did not alter the count of 1,194 unique profiles. The resulting restrictions were consolidated into 96 indication-level objectives. Restrictions were consolidated into 96 indication-level objectives. If dᵣⱼ was the disease direction assigned to effector j, the therapeutic direction was yᵣⱼ = − dᵣⱼ. This inversion encodes the operational goal of opposing the disease-associated molecular direction, not a claim that all disease biology is reversible.

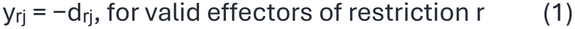

### 2.3 Fixed-depth signed nonlinear propagation

For each restriction, the input vector x^(t)^ was propagated through the signed network using three synchronous nonlinear updates. The depth was fixed and identical during training and downstream application. The three updates describe spatial passage through the network; they are not time points, doses or pharmacokinetic intervals. The hyperbolic tangent bounded the propagated state and reduced numerical domination by high-degree regions.

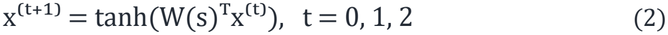

The final propagated value zᵣⱼ for an effector was combined with its therapeutic direction. We defined a signed directional numerator aᵣⱼ = mᵣⱼ zᵣⱼ yᵣⱼ and a magnitude term qᵣⱼ = mᵣⱼ | zᵣⱼ|, where mᵣⱼ indicated that the effector was valid. Directional agreement Dᵣ and maximum observable intensity Iᵣ were then combined into a bounded score.

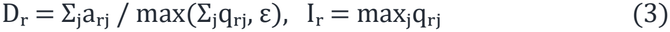

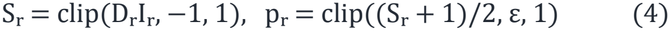

The value pᵣ is probability-like only in the sense that it is bounded between ε and 1. It is not a calibrated clinical probability. The model loss was the average negative log score across the R restrictions; its geometric compliance summary was exp(−L).

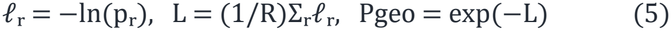

### 2.4 xModels training

We trained 100 independent xModels from stochastic initial sign assignments. Each model was optimized by adaptive local search with fixed-temperature Metropolis acceptance [17,18]. At every step, a candidate set of unknown edge signs was flipped and the complete objective was recomputed. Improvements were accepted; worsening moves were accepted with probability exp(−Δ/T). This is a practical Metropolis local-search rule. It is not Markov-chain Monte Carlo sampling and it is not strict simulated annealing because temperature was not progressively cooled.

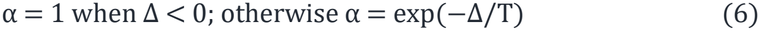

Training used a warm-up period followed by adaptive trimming of restrictions that were consistently well satisfied, while retaining at least 90% of restrictions in the active set. Canonical model metrics were always recomputed on all 96 restrictions, preventing the active set from redefining reported performance. Early stopping and checkpoint rules followed improvement thresholds rather than a fixed epoch count [19]. The target geometric compliance was 0.90 and the hard limit was 1,000,000 candidate steps per model. Robust summaries used medians and interquartile ranges [20]. This value was defined as an optimization goal rather than as a minimum criterion for model inclusion. Pairwise Hamming distance quantified structural diversity among sign assignments [21].

The xModels training process included therapeutic restrictions associated with inflammation, depression and other pathological conditions. Consequently, the network regions connecting the drug targets and inflammatory effectors investigated here were already exposed to training constraints. However, several considerations are relevant when interpreting the resulting mechanistic convergence. First, all predefined inflammatory effectors were treated under the same training criteria, without prioritizing particular proteins or imposing the specific mechanistic patterns subsequently identified. Only a subset emerged as recurrently relevant in the downstream analyses. Second, many of these effectors also participate in other pathological processes. Their surrounding network regions were therefore subject to additional, potentially competing constraints, requiring the inferred network functions to accommodate multiple therapeutic indications rather than inflammation alone. Third, although inflammation is inherently multicausal, its molecular effectors are highly interconnected, allowing different pharmacological perturbations to converge through shared signalling mechanisms. Finally, the 100 independently trained xModels exhibited substantial structural diversity, indicating that similar functional constraint satisfaction can be achieved through markedly different network configurations. Taken together, these considerations suggest that the recurrent mechanistic patterns are not merely a direct consequence of prioritizing specific inflammatory effectors during training. Rather, they represent responses conserved across structurally diverse network solutions constrained by multiple pathological contexts. Nevertheless, because inflammatory restrictions were included in training, this convergence should be interpreted as an internally supported mechanistic finding rather than independent validation. Its biological relevance requires confirmation through external experimental evidence.

Accordingly, the present analysis was not designed as an out-of-sample validation of anti-inflammatory activity or as a test of predictive generalization. The trained xModels ensemble was used as a common biologically constrained reference system in which the nine treatment templates could be compared under identical conditions. The inclusion of inflammatory restrictions therefore conditions the shared response patterns and prevents their interpretation as independent validation, but it does not invalidate the intended descriptive comparison of shared and treatment-specific mechanisms. Any claim of predictive performance or external generalizability would require evaluation against experimental data or biological constraints not used during training.

### 2.5 Ensemble quality and structural diversity

We reported the final all-restriction loss, geometric compliance, signal coverage, evaluable-restriction compliance, accepted training cycles and steps. Hamming distances were normalized by the 229,448 unknown signs. Edge-consensus bins described the fraction of edges with a given majority sign frequency. Training concordance is an internal consistency measure and must not be interpreted as external predictive accuracy.

Importantly, training constraints are not uniformly distributed across the Human Protein Network. They originate from known relationships between drug targets (Insets) and the disease effectors associated with their therapeutic indications (Outsets). Consequently, some network regions are constrained by multiple drug–indication relationships, whereas others are supported by fewer documented relationships. A higher local representation of Inset–Outset constraints does not necessarily imply better training performance; rather, it reflects greater availability of prior biological knowledge, which may reduce uncertainty in the inferred network functions. Conversely, regions subject to fewer constraints may retain greater structural uncertainty, limiting the confidence with which their inferred mechanisms can be generalized. Nevertheless, the high connectivity of the network makes it unlikely that these differences translate into completely independent or unconstrained regions. Both predefined link functions and training constraints influence signal propagation beyond their immediate molecular neighbourhoods, potentially affecting distant parts of the network.

Each of the 100 xModels was trained independently, generating alternative network configurations compatible with the available biological constraints. Accordingly, every drug-induced perturbation must be propagated and evaluated independently across all 100 xModels. The ensemble captures alternative mechanisms through which activation or inhibition of a drug target may influence the effectors associated with its therapeutic indication. Mechanistic conclusions are therefore derived from recurrent response patterns across independently trained xModels, when such patterns emerge, rather than from the behaviour of any individual network solution. Diversity was retained deliberately because multiple network explanations may remain compatible with the same observations [22,23].

### 2.6 Perturbation-based Mechanism of Action (PMOAS) and Effector Analysis

PMOAS propagated each treatment template through the shared xModels ensemble and a common reproducible sample of virtual healthy patients. xModels represent complementary molecular mechanisms, whereas the healthy-patient profiles represent inter-individual baseline variability. These two sources of variation were kept conceptually separate. Treatment inputs were propagated for the same three spatial cycles used during training.

For each disease effector, the desired treatment sign was defined as the opposite of the disease sign. Effectors were always retained for analysis, even when graphical pruning removed intermediate nodes from a displayed mechanism. Across patients, sign tests evaluated directional consistency and Benjamini–Hochberg correction controlled false-discovery rate [24]. For the main visual layer, an effector required FDR < 0.05, relevance score ≥ 0.50, non-zero effect and agreement with the desired direction. Results below these thresholds remained available in the full tables.

The use of randomly selected healthy-patient profiles in this analysis was intended to provide heterogeneous initial molecular states from which to examine how drug-induced perturbations propagate through the Human Protein Network toward disease-associated effectors. The functional relationships governing signal propagation are encoded in the independently trained xModels, whose training was based on drug-target and therapeutic-indication constraints rather than on the specific patients used in this analysis. Patient profiles therefore served primarily to initialize protein states and introduce baseline variability, not to represent patients with active inflammatory disease or to estimate clinical treatment responses. Although alternative synthetic or randomly generated initial states could also be considered for this mechanistic purpose, their equivalence to the healthy-patient profiles was not evaluated. The resulting analyses should consequently be interpreted as explorations of network-mediated drug effects across heterogeneous molecular initial conditions.

### 2.7 Mechanism graphs and target sensitivity

Candidate mechanism graphs were constructed from directed target-to-effector routes within four display hops. Leave-one-target-out analyses estimated how removing an input target changed downstream phenotype influence. A representation score prioritized explanatory nodes and routes for visualization. Graph pruning affected readability only and did not change the numerical analysis. Relative target sensitivity was normalized within each treatment template. Because all encoded target input weights were equal, this measure reflects network dependence under the project assumptions; it is not binding affinity, receptor occupancy, dose contribution or clinical potency.

### 2.8 Patient-level stability analysis

For every treatment template, patient-level molecular changes were oriented toward the disease-opposing direction and averaged over available effectors. The 100 xModels were split deterministically into two halves. A patient was considered evaluable only when the response direction agreed between halves, the full-ensemble score exceeded the exploratory margin and the score was larger than split-ensemble disagreement. A common 25% tail rule was used for extreme strata. Because evaluability requires a favorable score, the evaluable fraction is partly definition-driven. It is a mechanistic stability measure, not a predicted clinical response rate.

### 2.9 Pathway enrichment and safety screens

Gene-set enrichment used the complete ranked protein output rather than only displayed graph nodes. One hundred permutations were used, and a gene set required at least four annotated proteins. FDR-adjusted findings were considered confirmatory within the computational analysis; nominal results without FDR support were treated as exploratory. Safety and repositioning screens used hierarchical resampling across patients and xModels. These outputs were used to generate hypotheses and were not interpreted as clinical safety or indication claims.

## 3 Results

### 3.1 The xModels ensemble combined high internal compliance with broad structural diversity

All 100 xModels completed training with signal coverage of 100%. The median final loss was 0.1395 (interquartile range 0.1302–0.1564), corresponding to a median Pgeo of 86.98% (85.52–87.79%). Median evaluable-restriction compliance was 97.92%. Training required a median of 52.5 cycles and 52,500 candidate steps per model. The median Pgeo did not reach the prespecified optimization target of 90%, representing an absolute shortfall of 3.02 percentage points. This target was an optimization goal rather than a pass–fail criterion for model inclusion. Pgeo is the geometric mean of continuous probability-like scores across all 96 restrictions and reflects the aggregate strength of constraint satisfaction; it is not a classification accuracy or the percentage of restrictions satisfied. The lower Pgeo coexisted with 100% median signal coverage and 97.92% median directional compliance, indicating that most restrictions were satisfied in the intended direction even though their combined continuous score remained below the predefined target. All 100 independently trained solutions were retained to represent the diversity of network configurations rather than selecting only the highest-scoring models. The ensemble was therefore considered suitable for the descriptive, comparative and hypothesis-generating analyses presented here, but these internal metrics should not be interpreted as evidence of predictive accuracy.

Model agreement did not arise from convergence on one edge-sign solution. Median pairwise normalized Hamming distance was 49.90% (49.83–49.98%), close to the value expected for strongly different binary sign assignments. In addition, 93.132% of unknown edges had only 50% to <60% consensus across the ensemble, while only 21 edges reached 95% to 100% consensus. The ensemble therefore represents many alternative sign completions with similar aggregate constraint performance. Figure S1 shows convergence and diversity diagnostics.

### 3.2 Equal input weights produced unequal network dependence

The nine templates entered the same network through markedly different target architectures (Figure 2 and Table 5). Single-target templates were, by definition, fully dependent on GR (diflorasone) or XOR (bendazac). Multi-target templates were more informative. Fluticasone was dominated by PR (64.69%) and MR (30.18%), with GR contributing 5.13%. Hydrocortisone was dominated by MR (67.66%) rather than GR (32.34%). Dexamethasone was driven mainly by PXR (61.43%) and MR (33.60%), with only 4.97% assigned to GR. These percentages should be read as model sensitivities, not receptor affinities. The importance of MR/GR balance is biologically plausible [30], while fluticasone can interact with PR in vitro [31]; however, the precise dominance order remains a model-derived hypothesis.

**Figure 2.**
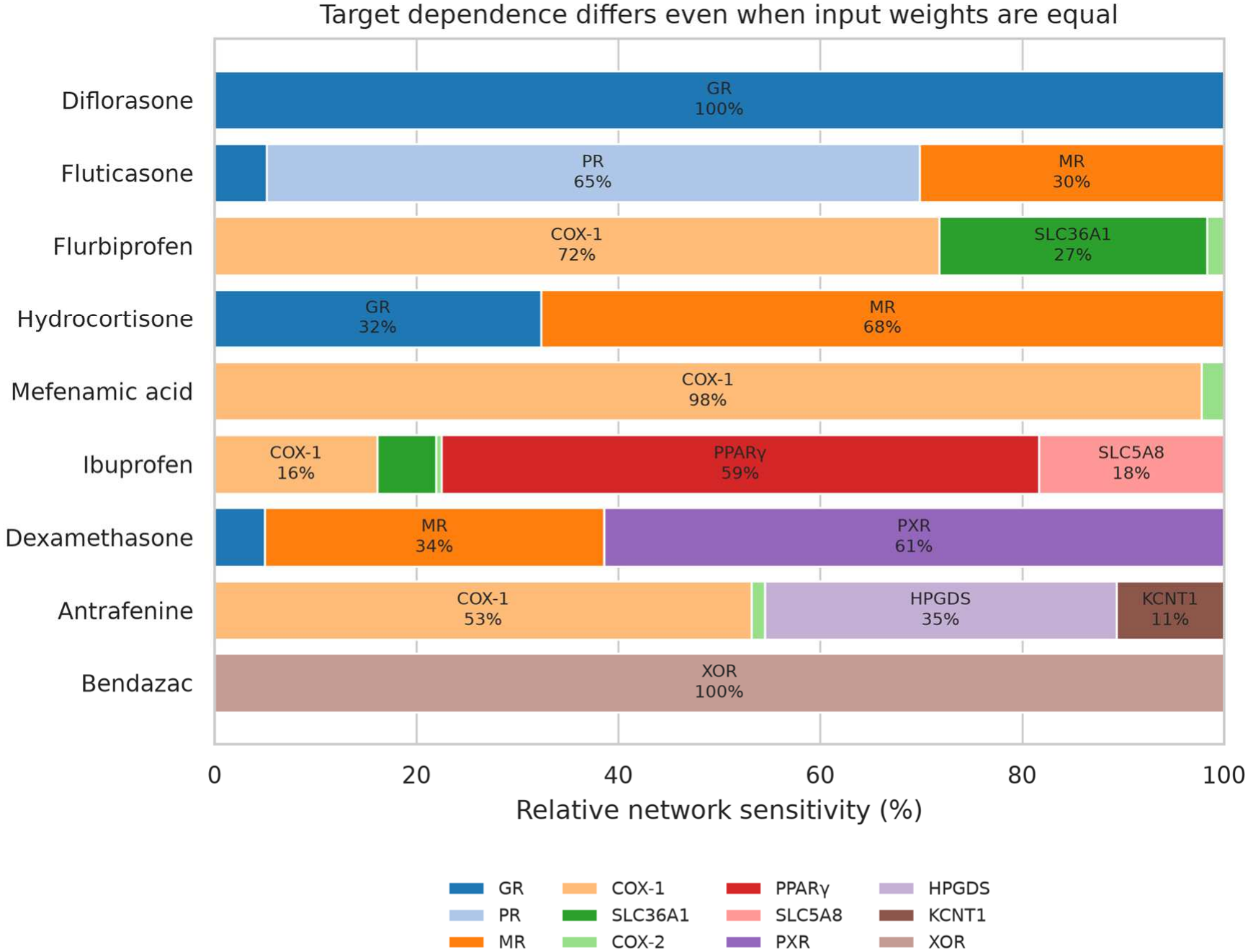
Relative target sensitivity within each treatment template. Bars sum to 100% within a template. Values were obtained from leave-one-target-out network sensitivity under equal encoded input weights. They do not represent binding affinity, receptor occupancy, exposure or clinical potency.

**Table 5.** Relative network sensitivity to encoded treatment targets.

| **Treatment** | **Dominant target dependencies** |
|---|---|
| Diflorasone | GR 100% |
| Fluticasone | PR 64.69%; MR 30.18%; GR 5.13% |
| Flurbiprofen | COX-1 71.79%; SLC36A1 26.52%; COX-2 1.70% |
| Hydrocortisone | MR 67.66%; GR 32.34% |
| Mefenamic acid | COX-1 97.76%; COX-2 2.24% |
| Ibuprofen | PPARγ 59.18%; SLC5A8 18.33%; COX-1 16.13%; SLC36A1 5.79%; COX-2 0.57% |
| Dexamethasone | PXR 61.43%; MR 33.60%; GR 4.97% |
| Antrafenine | COX-1 53.21%; HPGDS 34.84%; KCNT1 10.66%; COX-2 1.29% |
| Bendazac | XOR 100% |

Among NSAID-like templates, flurbiprofen depended mainly on COX-1 (71.79%) with a sizeable SLC36A1 component (26.52%), whereas the mefenamic-acid template was almost entirely COX-1 dependent (97.76%). Ibuprofen differed sharply: PPARγ carried 59.18% of relative sensitivity, ahead of SLC5A8 (18.33%) and COX-1 (16.13%). Experimental and pharmacogenomic literature supports both canonical COX pharmacology and a possible high-concentration PPARγ interaction for ibuprofen [32–34]. Antrafenine combined COX-1 (53.21%) with HPGDS (34.84%) and KCNT1 (10.66%).

### 3.3 Nine entry points converged on an IL-1β–MyD88–NF-κB effector core

The clearest result was convergence at the effector layer. IL-1β, MyD88 and NF-κB p65 were favorable in all nine templates (Figure 3; Table 6). This combination is coherent with established innate-immune signalling: MyD88 connects multiple receptors to NF-κB activation and inflammatory cytokine expression [25,26]. The result is important because it was recovered from templates entering through nuclear receptors, cyclooxygenase-related targets, mixed target profiles and XOR.

**Figure 3.**
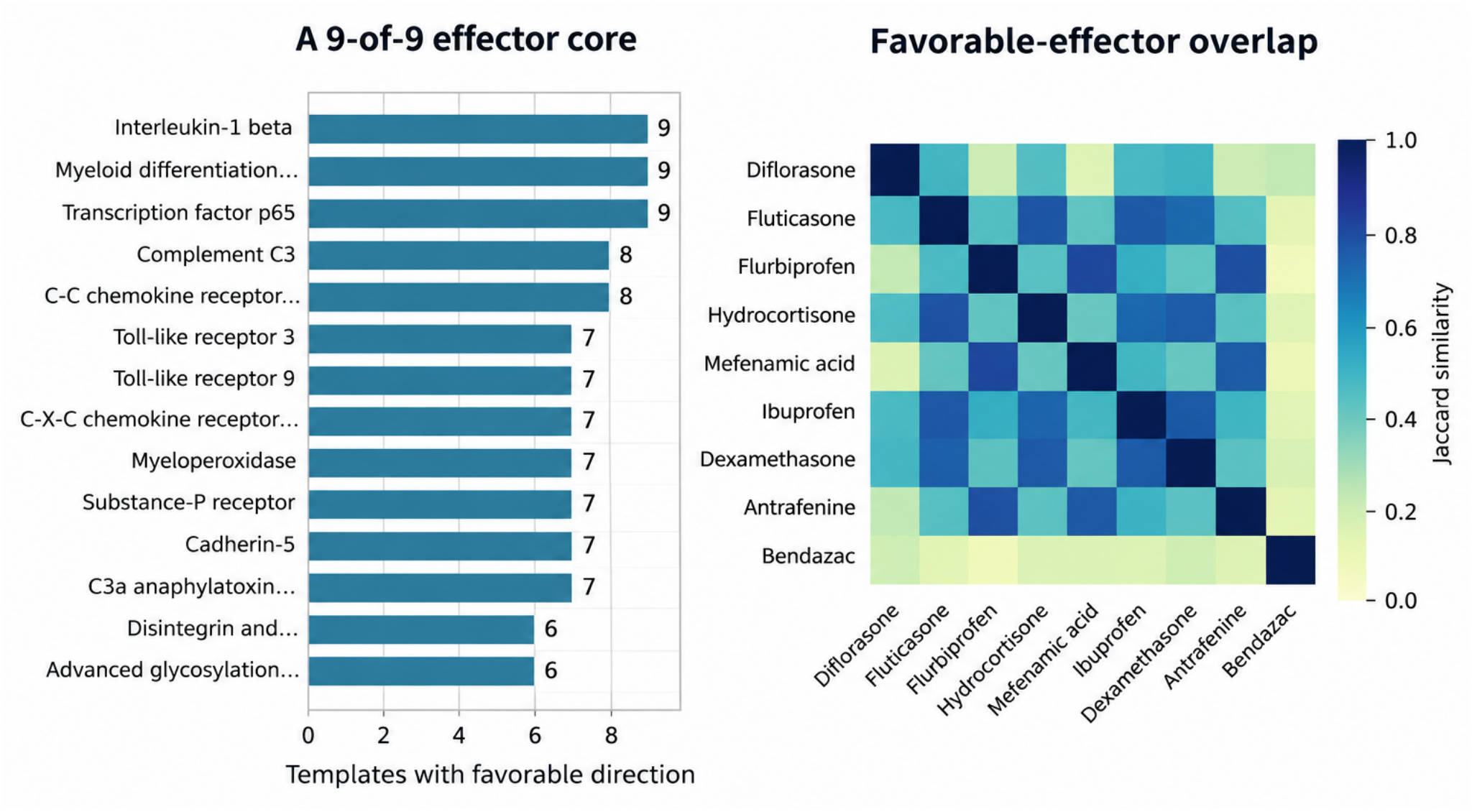
Shared favorable effectors and treatment similarity. Left, recurrence of favorable effector directions across the nine templates. Right, pairwise Jaccard similarity of favorable-effector sets. Darker cells indicate greater overlap.

**Table 6.** Recurrent favorable effectors across treatment templates.

| **Favorable recurrence** | **Effectors** |
|---|---|
| 9 of 9 | IL-1β; MyD88; NF-κB p65 (RELA) |
| 8 of 9 | Complement C3; CCR2 |
| 7 of 9 | TLR3; TLR9; CXCR2; C3aR1; myeloperoxidase; VE-cadherin; substance-P receptor |

*Favorable means that the simulated direction opposed the project disease direction and passed the project effector criteria. It does not mean that the protein is a direct drug target.*

The conserved layer extended beyond this three-protein core. Complement C3 and CCR2 were favorable in eight templates. TLR3, TLR9, CXCR2, C3aR1, myeloperoxidase, VE-cadherin and the substance-P receptor were favorable in seven. Complement and Toll-like receptor pathways are known to interact with inflammatory amplification and tissue damage [27,28]. Literature concordance supports the biological plausibility of the shared signal, but it does not validate the predicted magnitude or causal ordering of every route.

### 3.4 Shared direction was accompanied by treatment-specific magnitude and coverage

The size of the favorable-effector set varied from 7 for bendazac to 39 for fluticasone. Opposing-effect sets were also present in every template, ranging from 12 for bendazac to 53 for dexamethasone. Thus, none of the templates produced a uniformly favorable downstream state. Figure 4 shows that recurrent effectors could share direction while differing substantially in magnitude. Bendazac reached the three-protein core but lacked several of the broader recurrent signals, making it both compact and mechanistically distinct.

**Figure 4.**
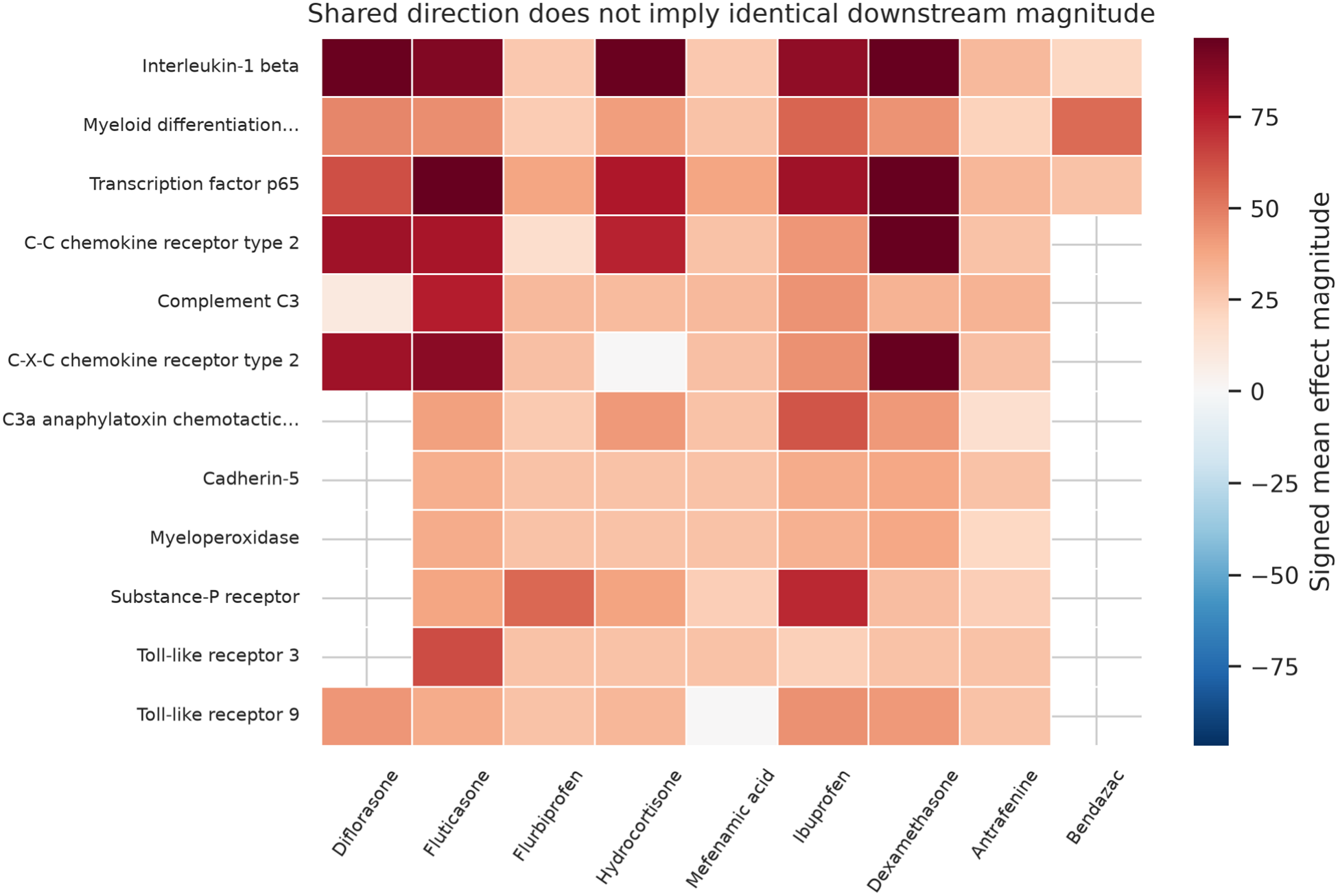
Signed mean effect magnitudes for recurrent effectors. Red indicates a disease-opposing direction and blue would indicate a disease-aligned direction. White cells indicate no qualifying value for that effector-template pair. Magnitudes are model outputs and should not be compared with drug potency.

The full-network mediator analysis supported the same central architecture from another angle. NF-κB p105 occurred in all nine mechanism networks; IL-8 occurred in eight; and MMP2, MMP9 and c-Fos occurred in seven. The repeated appearance of NF-κB family members, inflammatory cytokines, matrix-remodelling enzymes and AP-1-related proteins suggests that the convergent core is embedded in a larger inflammatory-response module rather than being an isolated three-node finding.

### 3.5 Treatment families were visible, but ibuprofen bridged them

Overlap of favorable effectors recovered intuitive treatment families. Flurbiprofen and mefenamic acid had the highest Jaccard similarity (0.83), followed by flurbiprofen and antrafenine (0.80). Among corticosteroid-like templates, fluticasone and hydrocortisone reached 0.79 and hydrocortisone and dexamethasone reached 0.75. These groupings were obtained from downstream effects rather than from drug-class labels.

Ibuprofen occupied an intermediate position. Its favorable set overlapped strongly with dexamethasone (0.76), fluticasone (0.76) and hydrocortisone (0.73), while retaining moderate overlap with flurbiprofen (0.55). The mixed pattern is consistent with the model’s strong PPARγ dependence in addition to COX-related inputs. By contrast, bendazac showed low similarity with the other templates and a much smaller favorable set. Figure 5 provides representative pruned mechanism graphs for a corticosteroid profile, two NSAID-related profiles and bendazac.

**Figure 5.**
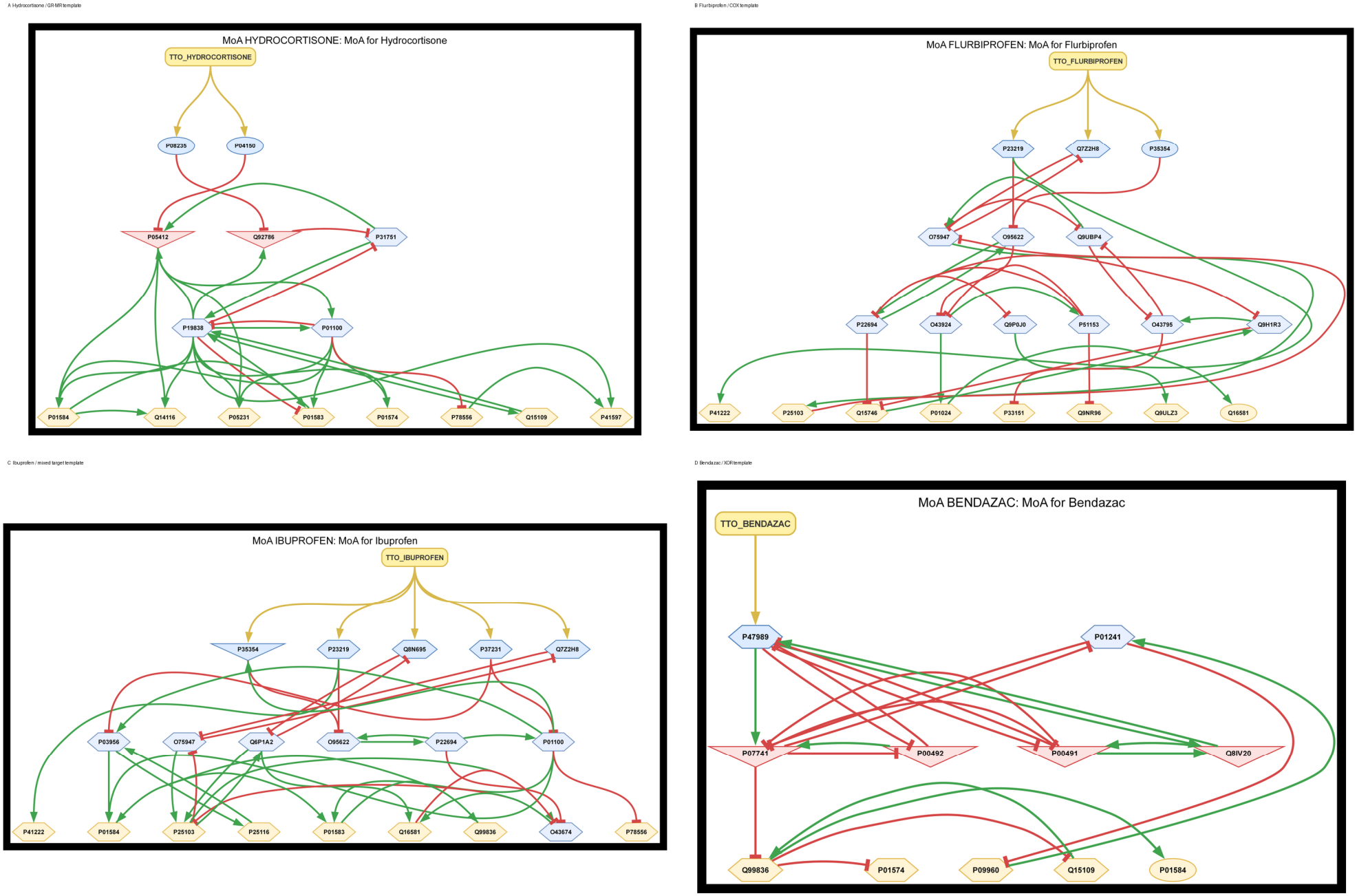
Representative simplified mechanisms of action. Green arrows denote activating relations and red blunt arrows denote inhibitory relations in the displayed signed networks. Yellow nodes are treatment or effector layers and blue/red intermediate nodes are model-selected mechanistic proteins. The panels show hydrocortisone, flurbiprofen, ibuprofen and bendazac. Graph pruning improves readability and does not remove proteins from the numerical analyses.

### 3.6 Patient-level scores revealed heterogeneity rather than a universal treatment order

The oriented response score was positive when a patient’s aggregate molecular change opposed the disease direction. Across all 100 virtual patients, only diflorasone (mean 0.039) and dexamethasone (mean 0.045) had positive average scores. Hydrocortisone was close to neutral (−0.022), while the remaining means ranged from −0.055 for ibuprofen to −0.188 for fluticasone. Distributions were broad and crossed zero for every treatment (Figure 6). This result argues against presenting the original response plot as a relative efficacy ranking.

**Figure 6.**
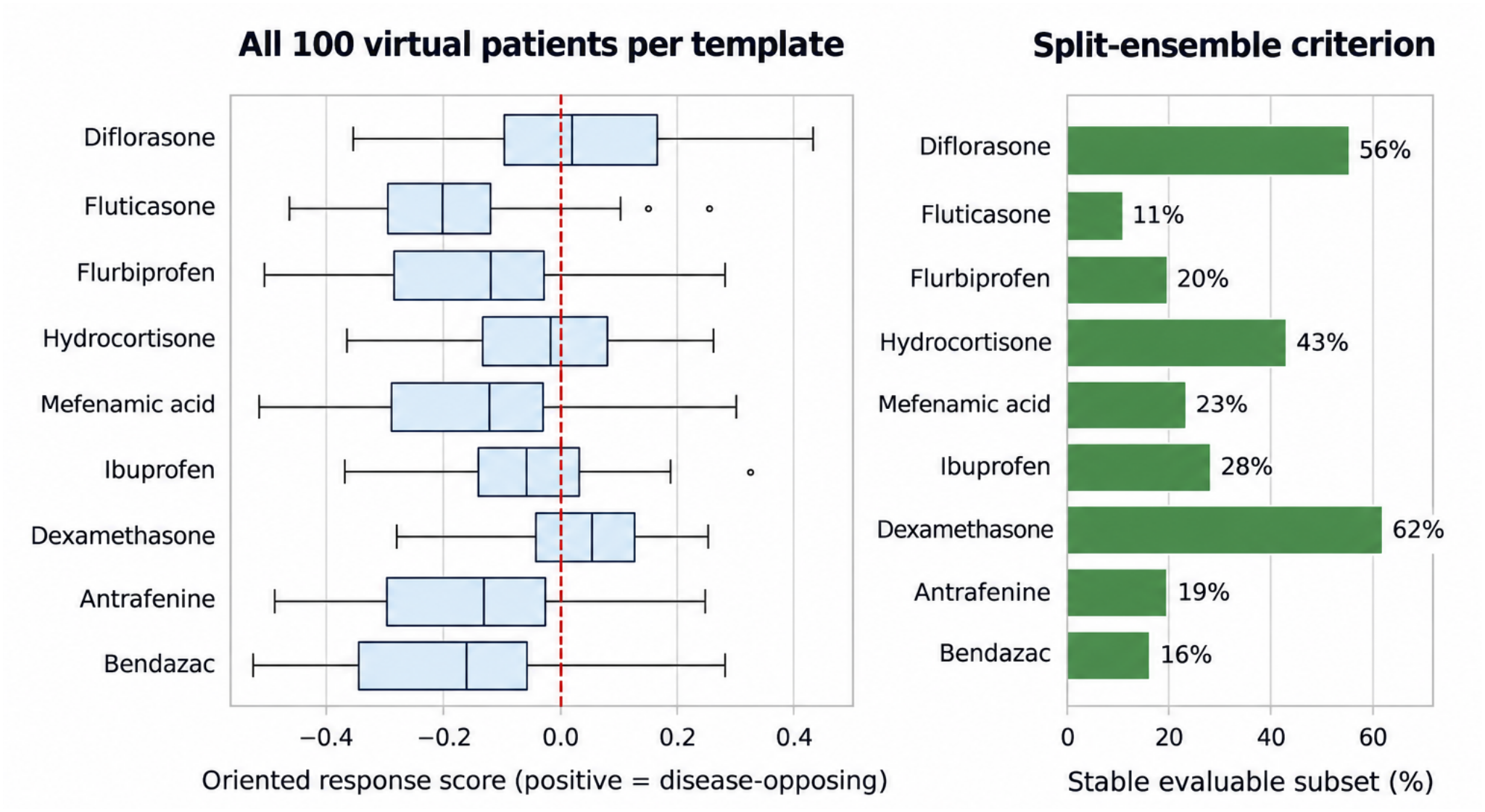
Patient-level oriented response and split-ensemble stability. Left, response-score distributions for all 100 virtual patients per treatment template; positive values oppose the disease direction. Right, fraction passing the favorable-direction and split-ensemble stability criterion. The right-hand percentages are computationally evaluable subsets, not predicted clinical response rates.

Every template nevertheless contained a favorable subset that remained directionally stable when the xModels ensemble was divided into two halves. The stable evaluable fraction ranged from 11% for fluticasone to 62% for dexamethasone (Table 7). These values cannot be interpreted as response rates because positive orientation is part of the evaluability definition and no clinical calibration was applied. Their useful interpretation is narrower: the same treatment perturbation can be mechanistically favorable in some baseline molecular states and unfavorable in others, and the ensemble can identify cases where the direction is robust to model splitting.

**Table 7.** Patient-level oriented response summaries.

| **Treatment** | **Mean score** | **Positive score** | **Stable evaluable subset** |
|---|---|---|---|
| Diflorasone | 0.039 | 56% | 56% |
| Fluticasone | −0.188 | 11% | 11% |
| Flurbiprofen | −0.134 | 21% | 20% |
| Hydrocortisone | −0.022 | 45% | 43% |
| Mefenamic acid | −0.133 | 24% | 23% |
| Ibuprofen | −0.055 | 34% | 28% |
| Dexamethasone | 0.045 | 63% | 62% |
| Antrafenine | −0.138 | 20% | 19% |
| Bendazac | −0.170 | 18% | 16% |

*Each template used 100 virtual patients. Positive-score percentages and stable evaluable subsets are descriptive properties of the simulation and are not clinical endpoints.*

### 3.7 Pathway and safety outputs remained exploratory

Gene-set enrichment produced nominal pathway patterns for several templates, but no consistent set of pathway findings passed the planned FDR threshold across the comparison. We therefore provide representative enrichment plots in Figure S2 and do not use them as a central claim. The safety and secondary-pathology screens were similarly treated as exploratory. Their main contribution was to identify hypotheses for later targeted analyses, not to establish adverse-event profiles or new indications.

## 4 Discussion

### 4.1 A conserved inflammatory core emerges from distinct pharmacological entries

The main biological result is convergence. Nine target templates, including corticosteroid-like, NSAID-like, mixed and XOR-centred perturbations, all moved IL-1β, MyD88 and NF-κB p65 in the disease-opposing direction. This core is compatible with established innate-immune biology [25,26], and the recurrent complement and chemokine signals are also supported by known inflammatory cross-talk [27,28]. The value of the simulation is not that these molecules were previously unknown. Rather, the known biology provides an internal plausibility check for the same framework that also generated treatment-specific and less established hypotheses.

Convergence did not mean equivalence. Templates differed in the number of favorable and opposing effectors, in target sensitivity, in downstream magnitude and in patient-level distributions. This is the central practical message: two drugs can share an anti-inflammatory core while reaching it through different routes and leaving different molecular residues around it. Such differences may matter when selecting biomarkers, designing combinations or anticipating context-dependent effects.

### 4.2 Drug-class structure and model-derived hypotheses

The downstream similarity map recovered plausible corticosteroid and NSAID families without using those labels as an outcome. Glucocorticoid actions involve both direct transcription and interference with inflammatory transcription factors such as NF-κB and AP-1 [29,36]. The prominence of MR and PXR in some corticosteroid templates should be tested experimentally, because model sensitivity is not a substitute for receptor pharmacology. Likewise, the fluticasone PR component is plausible from binding data [31], but the large predicted downstream dependence is a hypothesis.

The ibuprofen profile is especially interesting. Its position between NSAID and corticosteroid clusters follows from a mixed target architecture dominated by PPARγ. COX inhibition remains the canonical explanation for ibuprofen pharmacology [3,32], yet experimental work shows that ibuprofen can modulate PPARγ at relevant high concentrations [33,34]. The model therefore suggests a context in which a secondary target could reshape downstream inflammatory effects. Prospective concentration-dependent studies would be needed to determine whether this contribution is important in vivo.

Bendazac was the clearest outlier. It retained the core three effectors but produced a compact favorable set and weak overlap with the other templates. The input encoded XOR as its sole target. Older experimental work has questioned whether bendazac acts as a direct free-radical or xanthine-oxidase inhibitor and proposed protein interactions as an alternative explanation [35]. This discrepancy is useful rather than inconvenient: it marks the bendazac target assumption as a priority for revision or orthogonal validation.

### 4.3 Heterogeneity is more informative than a treatment ranking

The patient-level analysis changes the interpretation of the project. A chart of treatment means can easily look like comparative efficacy, but the underlying score is a disease-oriented molecular summary without clinical calibration. Moreover, the evaluable subset explicitly requires favorable and split-stable direction. We therefore avoid calling these percentages responders. The defensible result is that baseline molecular state changes the sign and magnitude of the simulated perturbation, and that some directions are more robust to model uncertainty than others.

This distinction matters for future in silico clinical trials. xModels describe mechanism uncertainty, while virtual patients describe baseline biological variability. Keeping these axes separate allows a response to be called stable only when it persists across alternative network completions. A later clinical-trial layer could add exposure, dose, longitudinal dynamics and empirical outcome calibration, but those elements are not present here.

### 4.4 What the xModels ensemble adds

The ensemble did not collapse to one inferred network. Nearly half of unknown signs differed between a typical pair of models, while therapeutic-direction performance remained similar. This means that the restrictions constrain network function more strongly than they identify individual edge signs. For downstream inference, agreement across such heterogeneous models is potentially more convincing than agreement across near-duplicates. For biological interpretation, however, a consensus result still depends on the shared topology, input restrictions and propagation rule.

The methods presented here define xModels as a population-based multi-start adaptive Metropolis local search for signed network completion. This wording is deliberate. The algorithm is not a probabilistic posterior sampler, not conventional MCMC, not strict simulated annealing and not a classifier whose compliance can be called accuracy. Clear terminology is essential if the model family is to be cited in future studies.

### 4.5 Limitations and validation priorities

Because inflammatory restrictions contributed to xModels training, recovery of an inflammatory core cannot be considered evidence of external predictive validity. The purpose of the present study was comparative and descriptive: to examine how distinct target templates propagate within the same constrained model ensemble and to distinguish shared responses from treatment-specific branches. The resulting mechanisms should therefore be interpreted as internally conditioned hypotheses requiring independent experimental validation.

Several limitations define the scope of the conclusions. First, three propagation cycles represent a fixed network-propagation depth and cannot reproduce pharmacokinetics, dose-response relationships or time-dependent adaptation. Second, relative target sensitivity was evaluated using identical encoded affinity values for all available drug-target interactions. This deliberate standardization was intended to isolate the effects of different target combinations on inflammation rather than to compare the compound-specific pharmacological properties of the selected drugs. Accordingly, the nine treatment templates represent distinct target profiles documented in our database, with representative drug names serving as identifiers rather than defining compound-specific models. No quantitative benchmarking against previously published treatment outcomes was performed, as this was beyond the scope of the study. Nevertheless, the biological roles of the relevant proteins and the identified mechanistic patterns were assessed against existing knowledge of the drugs’ mechanisms of action. Importantly, all reported mechanistic outputs were obtained directly from the independently trained xModels, without developing or retraining models specifically for the drugs investigated in this study.

## 5 Conclusions

Distinct anti-inflammatory target templates converged on a conserved IL-1β–MyD88–NF-κB response core while retaining clear differences in target dependence, effector coverage, downstream magnitude and patient-level stability. The shared core is supported by established inflammatory biology, which increases confidence in using the same framework to prioritize less familiar hypotheses. At the same time, opposing effects and broad score distributions show that no template can be described as uniformly favorable.

The xModels ensemble provides a useful way to represent mechanism uncertainty: 100 structurally different signed networks satisfied the same therapeutic-direction constraints with high internal compliance. Combined with virtual-patient variation, this permits mechanistic questions ranging from shared pathway analysis to future in silico clinical trials. The present work should be read as a hypothesis-generating systems-pharmacology study. Its next step is targeted experimental and clinical validation, not direct treatment ranking.

## 6 Data, code and reporting statements

### Data provenance

All project numbers, model outputs, tables and figures in this manuscript were derived from the INFLAMACION report, its complete exported tables and the original project image/DOT assets. External publications and regulatory documents were used for epidemiological context, methods positioning and biological interpretation; no external dataset was added to the project analysis.

### Code availability

The computational platform, PMOAS workflow and xModels implementation were independently developed proprietary software. Source code and trained model objects are not publicly distributed. The methodological procedures, equations, training settings and interpretation limits are reported here to support independent evaluation and reimplementation.

### Ethics

This work is an in silico study based on de-identified public molecular resources assembled in the project repository and does not report a new intervention in human participants.

### Funding

This research received no external funding.

### Competing Interests

E.R. declares a potential interest in the future commercial provision of scientific services based on computational tools related to those used in this study. No commercial activities, financial arrangements, or revenues associated with these tools currently exist. The remaining authors declare no competing interests.

### Use of AI-Assisted Technologies

The computational methodologies and software tools underlying this study were independently conceived and developed by the authors, building upon more than 15 years of professional experience in computational systems biology, network pharmacology, clinical trials and mechanistic modelling. Generative artificial intelligence (ChatGPT, OpenAI) was used as an assisting tool during selected stages of software development, technical refinement, troubleshooting and manuscript preparation. The scientific hypotheses, methodological framework, computational models, and interpretation of results remained under the responsibility and scientific direction of the authors. AI-assisted outputs were subject to human review and validation, and the authors take full responsibility for the accuracy, integrity, and scientific content of the published work.

## 7 Author contributions

The computational software underlying this study was independently conceived, designed, developed and implemented by J.M.M., drawing on expertise in computational systems biology, network pharmacology and mechanistic modelling, and using personal computational resources. E.R. contributed operational guidance, systematic monitoring and validation of computational workflows, supporting consistency and methodological robustness. X.D. provided scientific supervision and expert guidance in biological and molecular interpretation, critical discussion and manuscript review. The source code is not distributed as part of this publication.

## Supplementary figures

**Figure S1.**
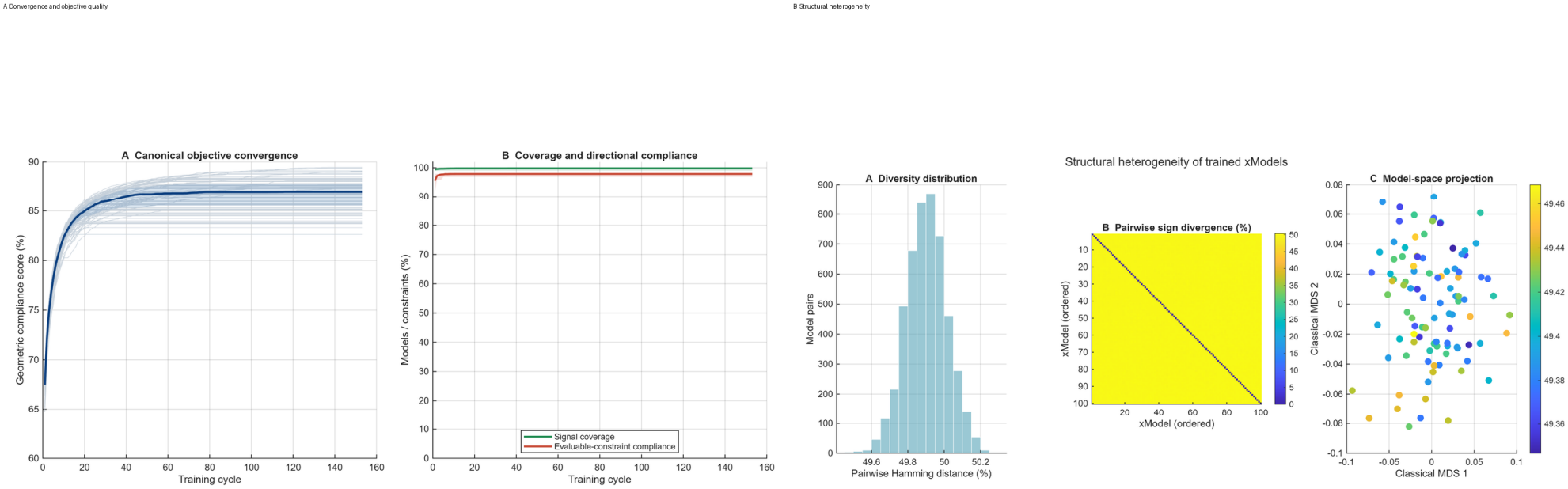
xModels training diagnostics. A, convergence and objective-quality summaries across independent starts. B, structural heterogeneity across the trained ensemble. Metrics are internal training diagnostics and not external prediction accuracy.

**Figure S2.**
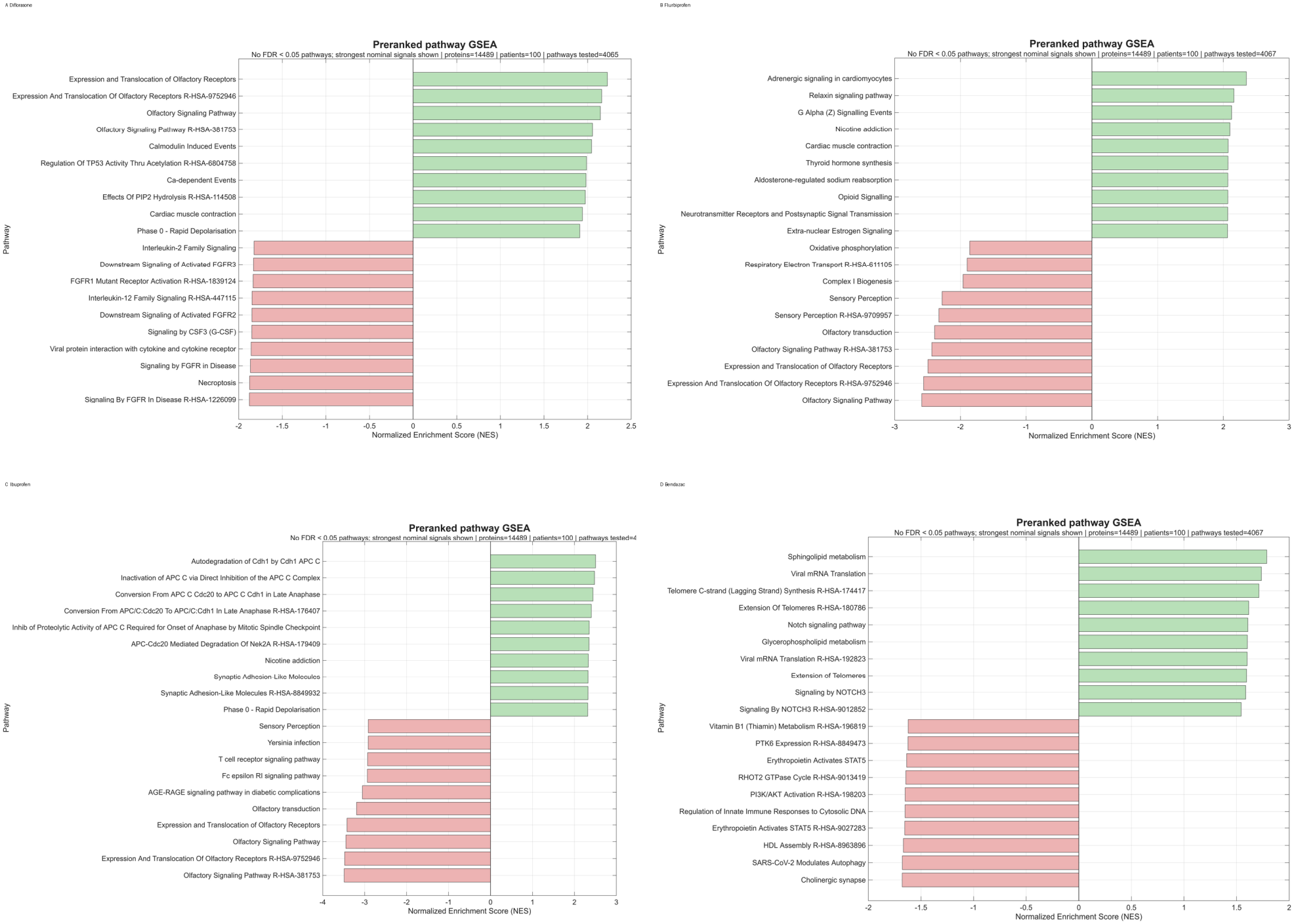
Representative exploratory pathway-enrichment outputs for diflorasone, flurbiprofen, ibuprofen and bendazac. These panels are shown for transparency; pathway claims were not advanced when FDR support was absent.

## Notes

### Competing Interest Statement

The authors have declared no competing interest.

